# Researchers judged AI-assisted evaluation more strictly as the evaluator

**DOI:** 10.64898/2026.12.08.772464

**Authors:** Hiroyuki Okada, Shigeto Seno, Mitsuaki Ono, Ung-il Chung, Naganari Ohkura

**Affiliations:** Department of Clinical Biotechnology, Center for Disease Biology and Integrative Medicine, Graduate School of Medicine, The University of Tokyo, Tokyo, Japan; Department of Bioinformatic Engineering, Graduate School of Information Science and Technology, The University of Osaka, Osaka, Japan; Department of Oral Rehabilitation and Regenerative Medicine, Okayama University Graduate School of Medicine, Dentistry and Pharmaceutical Sciences, Okayama, Japan; Department of Bioengineering, Graduate School of Engineering, The University of Tokyo, Tokyo, Japan; Department of Frontier Research in Tumor Immunology, Graduate School of Medicine, The University of Osaka, Osaka, Japan

## Abstract

Generative artificial intelligence (AI) is entering peer review while rules remain fragmented. Prior work reported algorithm aversion and self-favouring judgements of AI use. Here we embedded two preregistered randomized vignette experiments and an optional AI reflection in three live life-science audiences in Japan (n = 285). Contrary to our registered prediction, confidentiality-preserving AI in document evaluation was rated less acceptable from the evaluator’s seat than from the evaluated seat (51% versus 73% acceptable), and a within-person seat swap showed the same direction. In exploratory analyses, this shift appeared among researchers rather than students, and evaluator-seat answers were faster. In a second experiment on irreplaceable clinical samples, respondents preferred to consult a candid rather than flattering AI again, while flattery did not detectably shift their choice to use all samples. Nearly four-fifths of respondents completed the optional reflection, where adaptive AI follow-up questions elicited longer, more sustained writing while preserving most initial judgements. Together, these findings point towards governance built on confidential institutional tools, task-specific rules and candid research AI, while showing how live-audience experiments can keep research-ethics policy aligned with rapidly evolving practice.

---

LARGE LANGUAGE MODELS are entering scientific evaluation, with an estimated 6.5 to 16.9% of peer reviews at major machine-learning conferences substantially AI-modified ^1^ and automated feedback overlapping measurably with human reviews ^2^. Governance remains fragmented across funders, journals and committees, from US National Institutes of Health prohibitions on confidentiality grounds ^3^ to conditional International Committee of Medical Journal Editors disclosure rules ^4^ and Committee on Publication Ethics authorship guidance ^5^, and surveys report widespread policy uncertainty ^6,7,8,9^.

Prior work predicts a self-favouring asymmetry in AI-assisted evaluation. People detect bias more readily in others than in themselves ^10^, judge their own AI assistance more favourably than peers’ use ^11^ and expect greater peer reliance on AI tools ^12^. Meanwhile, algorithm aversion ^13^ and resistance to medical AI ^14^ make people wary of algorithmic judgement when evaluated, while visible AI users face social penalties ^15^. Separately, language models trained with human feedback exhibit sycophancy that can reinforce flawed premises and foster user dependence ^16,17,18^.

What remains unknown is how working scientists judge confidential AI across opposite sides of peer review, whether sycophantic advice sways irreversible experimental choices or erodes trust among domain experts, and whether live audiences will engage in structured AI-assisted ethical reflection without destabilizing their norms. Existing guidelines address single actors in isolation, and most surveys rely on self-selected online samples rather than controlled comparisons.

To address these gaps under realistic social conditions, we deployed a preregistered live-audience platform, Audience Response Engagement live (ARE-live) ^9^, across three Japanese life-science settings: a genomics conference (NGS EXPO 2026), an English-language graduate lecture (Okayama University) and a research-ethics luncheon seminar at BMB2026 (the joint meeting of the 99th Annual Meeting of the Japanese Biochemical Society and the 49th Annual Meeting of the Molecular Biology Society of Japan). All venues used twelve frozen, concealed-block versions ^19^ combining two randomized experiments (predicting greater evaluator leniency), a within-person swap, millisecond timing, everyday ethics scenes, a one-year comparison ^9^ and an optional safeguarded two-turn AI reflection.

## Results

### Three live audiences under one protocol

Within the three analysis windows (Methods), 328 questionnaires were submitted and 43 (13.1%) were marked “Do not use my answers”, leaving a pooled confirmatory sample of n = 285: 103 at the genomics conference talk (NGS EXPO 2026, Nara, 21 October 2026), 19 at the graduate lecture (Okayama University, 6 November 2026, delivered in English) and 163 at the research-ethics luncheon seminar “AI and Research Ethics” at BMB2026 (Yokohama, 3 December 2026) (Fig. 1a,c). Responses arrived in one short burst in each room: the central 80% of submissions (10th to 90th percentile) arrived within 2.1 min at the conference talk, 3.2 min at the lecture and 4.5 min at the luncheon seminar. The median time to complete the questionnaire was 3.5 min (209 s): 3.21 min at NGS EXPO, 3.57 min at the BMB2026 luncheon seminar (Mann-Whitney P = 0.002 versus NGS EXPO) and 5.85 min at the English-first lecture (Fig. 1a,b).

**Fig. 1.**
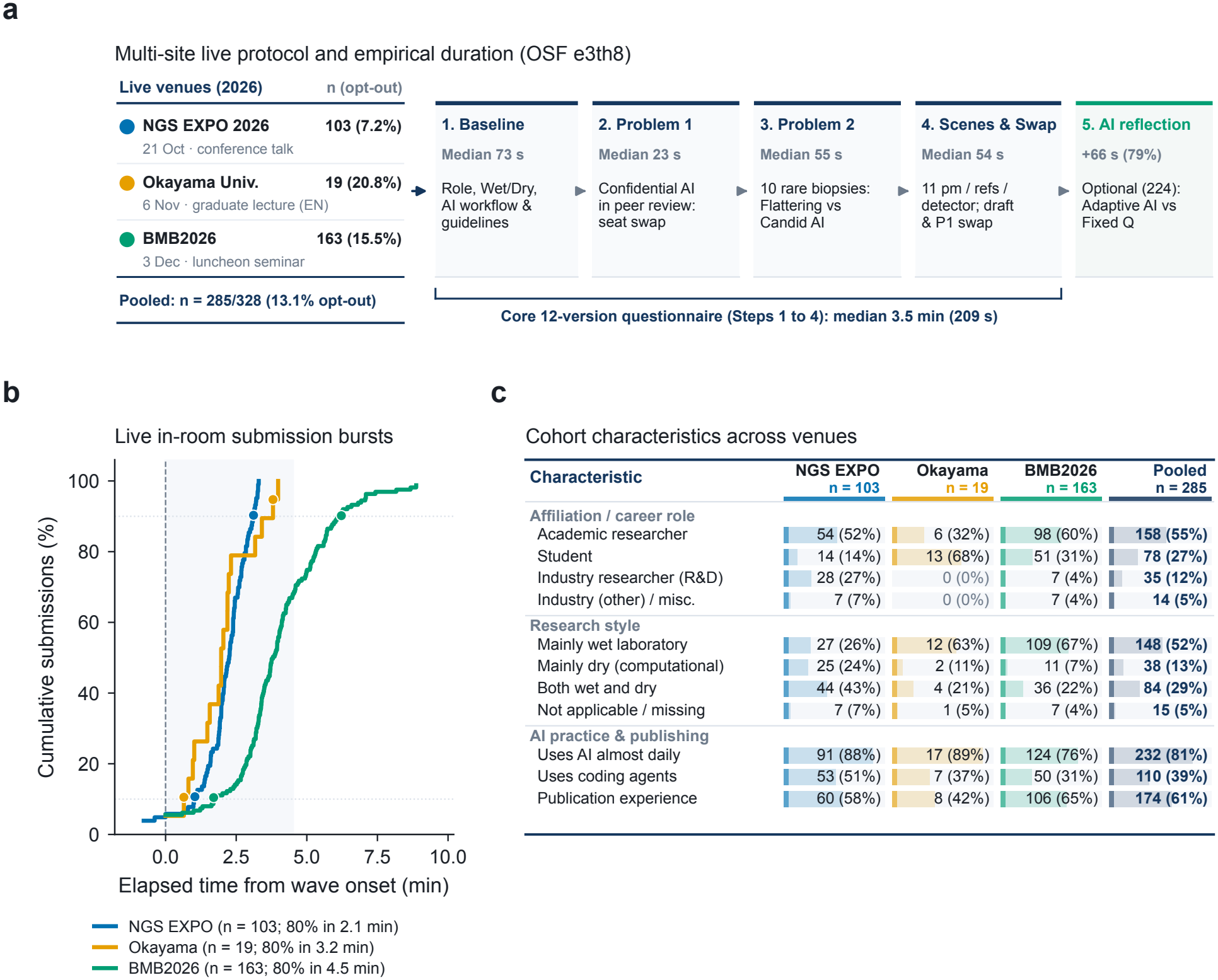
Live-audience platform (ARE-live), response timing and audience characteristics. **a**, Five-step multi-site protocol across NGS EXPO 2026 (n = 103), Okayama University (n = 19) and BMB2026 (n = 163; pooled n = 285 after 43 opt-outs [13.1%] of 328 submissions) with median step durations (core questionnaire, 3.5 min; optional AI reflection, +66 s). **b**, Cumulative submission curves aligned to room wave onset (5th percentile), showing synchronized 10th to 90th percentile bursts (2.1 to 4.5 min, shaded). **c**, Cohort characteristics across venues and pooled (counts and percentages; bars scaled 0 to 100%).

The three audiences differed in composition (Fig. 1c): industry researchers accounted for over a quarter of the conference audience, students formed the majority at the lecture and nearly a third at the seminar, and primarily wet-laboratory respondents made up two-thirds of the seminar. Generative AI use was widespread at every venue: 81% used generative AI almost daily, 39% used coding agents, 55.1% (157/285) deliberately switched models and 61.1% (174/285) adjusted reasoning effort (Extended Data Fig. 3a). Depth of use differed by research style: coding-agent use was reported by 63.2% (24/38) of primarily computational respondents versus 24.3% (36/148) of primarily wet-laboratory respondents (Fisher P = 1.2 × 10^−5^; frequent coding-agent use 47.4% (18/38) versus 8.8% (13/148), P = 2.9 × 10^−7^), yet clear institutional AI guidelines were rare across all styles (17.2% (49/285) overall; Extended Data Fig. 3a,b). Concealed permuted-block allocation yielded 19 to 28 respondents per version, 147 and 138 across the two seats of problem 1 and 146 and 139 across the two reply arms of problem 2. The largest standardized differences between randomized arms were 0.18 for career stage and 0.15 for research style (Extended Data Fig. 3c,d and Extended Data Table 2).

### Problem 1: stricter as the evaluator

In problem 1, all respondents read the same scenario: the evaluation of an important document (a paper, report or proposal) was due the next day, and the evaluator decided to have an AI that neither stores nor trains on inputs help to read the document, summarize it or draft the evaluation comments (one task, randomly assigned). Mirror wording placed respondents either in the evaluator’s seat (“You are asked to evaluate an important document someone else wrote”) or in the evaluated seat (“An important document you wrote … is being evaluated”). Acceptability was rated on four worded levels from acceptable (4) to unacceptable (1).

Contrary to our registered prediction, and to what prior reports of self-favouring judgements of AI use would suggest, acceptability was lower from the evaluator’s seat (Fig. 2b). Mean acceptability was 2.47 (n = 147) in the evaluator’s seat versus 2.88 (n = 138) in the evaluated seat. In the registered ordinary least squares model adjusted for AI task and site with HC3 standard errors, the evaluator minus evaluated difference was −0.38 (95% CI −0.61 to −0.16; P = 0.001; Holm-adjusted P = 0.002; Cohen’s d = −0.42), consistent with the registered Welch check (−0.41; 95% CI −0.63 to −0.18). Expressed as proportions, 51.0% (75/147) of respondents in the evaluator’s seat versus 73.2% (101/138) in the evaluated seat judged the AI use acceptable or somewhat acceptable (difference −22.2 percentage points; 95% CI −32.6 to −10.9). Across AI tasks, drafting evaluation comments was judged less acceptable than reading assistance (−0.36; 95% CI −0.62 to −0.09), and the seat difference did not vary detectably across the three tasks (seat by task F(2, 277) = 0.34, P = 0.72; Fig. 2b).

**Fig. 2.**
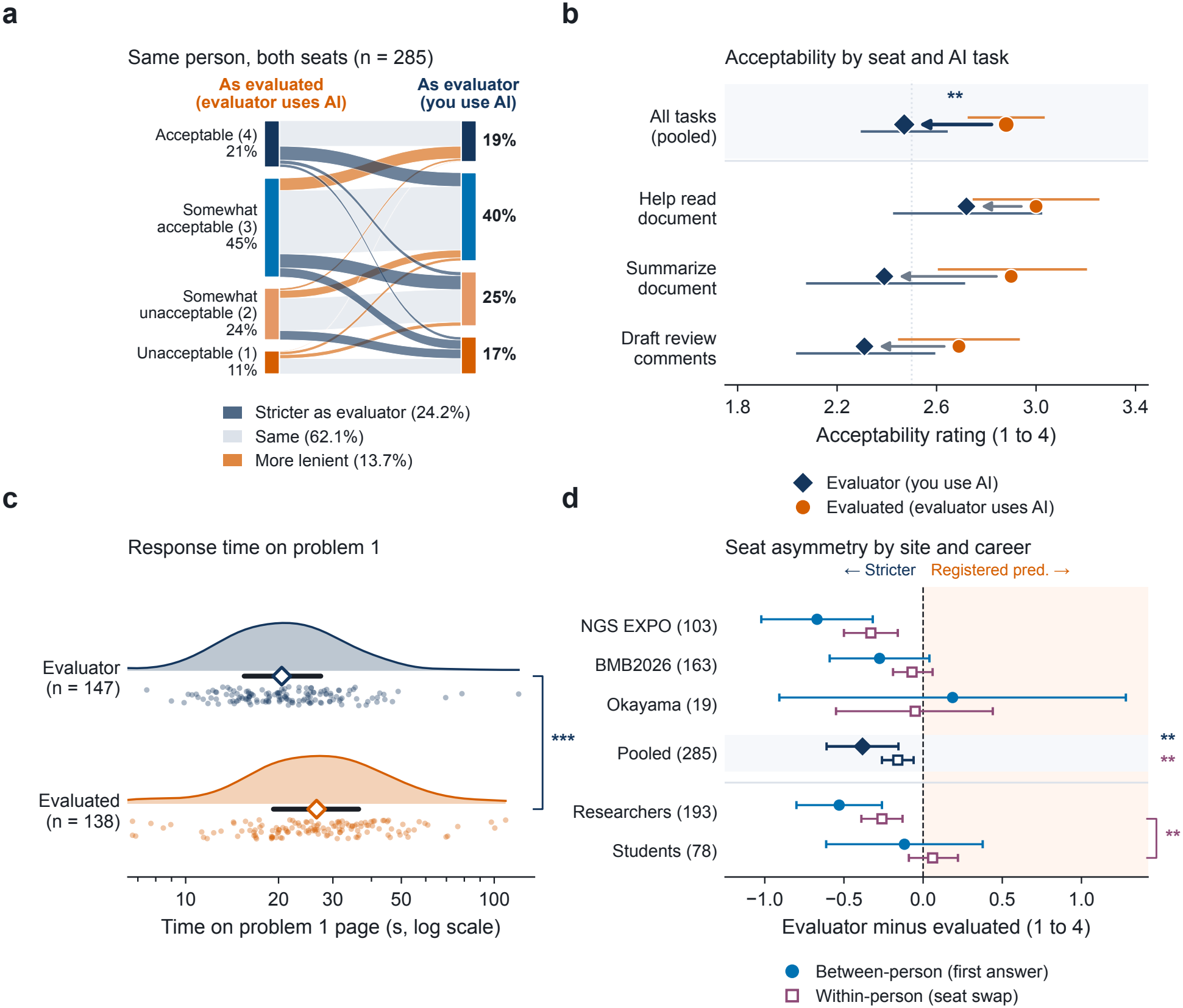
Problem 1: evaluator-stricter asymmetry, response time and career stage. **a**, Within-person alluvial flow between the evaluated seat (left) and evaluator’s seat (right) across all 285 respondents: stricter as evaluator (navy, 24.2% (69/285)), unchanged (grey, 62.1% (177/285)) and more lenient (vermilion, 13.7% (39/285); paired P = 0.002). **b**, Between-person means and 95% CIs pooled and by AI task (evaluated, vermilion circles, 73% acceptable; evaluator, navy diamonds, 51% acceptable; seat by task P = 0.72). **c**, Exploratory response-time rainclouds on problem 1 (log scale; medians 26.6 s versus 20.5 s; Mann-Whitney P = 5.4 × 10^−6^). **d**, Forest plot of between-person (filled; Holm P = 0.002) and within-person (open; P = 0.002) effects by venue and career stage (exploratory non-students versus students, Welch P = 0.002; shaded zone > 0, registered prediction). **P <0.01, ***P <0.001.

On the final page, after the intervening problems, every respondent answered problem 1 again from the opposite seat, with the same AI task and with their initial rating displayed. This registered key secondary outcome showed the same direction within person (Fig. 2a): the mean within-person difference d (evaluator minus evaluated) was −0.16 (s.d. 0.87; 95% CI −0.26 to −0.06; paired t(284) = −3.15, P = 0.002; Wilcoxon P = 0.002 across 108 non-zero differences). Whereas 62.1% (177/285) gave the same rating from both seats, 24.2% (69/285) rated the use lower from the evaluator’s seat and 13.7% (39/285) rated it higher, with no detectable order effect (−0.06; 95% CI −0.26 to 0.15).

### Response time and career stage

Two exploratory analyses helped to characterize this reversal. First, page-level timing (Methods) showed an asymmetry in response time on problem 1 (Fig. 2c). Although the evaluated-seat vignette was 6 to 10 characters shorter than the mirror evaluator-seat text, respondents assigned to the evaluated seat took 6.1 s longer at the median (median 26.6 s, interquartile range (IQR) 19.2 to 36.4 s versus 20.5 s, IQR 15.5 to 27.4 s in the evaluator’s seat; Mann-Whitney P = 5.4 × 10^−6^; rank-biserial r = 0.31). In a log-linear model adjusted for AI task and site, evaluated-seat responses took 29.6% longer (95% CI 13.8 to 47.7%; P = 0.0001). The difference was in the same direction at every venue (conference talk 25.5 versus 20.3 s, P = 0.003; lecture 31.8 versus 25.5 s; seminar 26.7 versus 20.8 s, P = 0.0009), and respondents in the evaluator’s seat who chose “unacceptable” had the shortest median time of all (16.1 s). Further adjustment for each respondent’s own answering speed (Methods) changed neither the longer response time in the evaluated seat (30.7% longer, 95% CI 16.4 to 46.6%, P = 7.4 × 10^−6^) nor the primary acceptability difference (b = −0.39, 95% CI −0.62 to −0.16, P = 0.0008).

Second, we examined the seat difference by site and by career stage (Fig. 2d). Across venues, the between-person seat gap was largest at the conference talk (−0.67; 95% CI −1.02 to −0.32; 44.4% (24/54) versus 81.6% (40/49) acceptable), smaller at the luncheon seminar (−0.28; 95% CI −0.59 to 0.04; acceptable-share difference −16.0 percentage points, 95% CI −30.0 to −1.1) and imprecise in the small lecture (0.19; 95% CI −0.91 to 1.28), with no significant seat by site interaction (F(2, 277) = 1.96, P = 0.14). Within person, however, the shift was smaller at the seminar than at the conference talk (registered regression site term 0.26; 95% CI 0.05 to 0.48; P = 0.02). In an exploratory split by career stage, researchers (academic or industry research staff; n = 193) showed a within-person evaluator-stricter shift (mean d = −0.26; 95% CI −0.39 to −0.13; P = 0.0001), whereas students (n = 78) showed none (mean d = 0.06; 95% CI −0.09 to 0.22; P = 0.41; difference between all non-students and students −0.31, 95% CI −0.51 to −0.11, Welch t = −3.09, P = 0.002). The contrast remained after adjustment for venue in a regression with HC3 standard errors (student term 0.27; 95% CI 0.04 to 0.49; P = 0.02). Because student share, language and setting covaried across sites, we treat this career-stage contrast as an exploratory finding rather than a confirmed moderator.

### Problem 2: flattering versus candid AI

In problem 2, respondents imagined holding ten irreplaceable rare-disease clinical biopsies, each consumed in a single run, with expiring fiscal-year funding sufficient only for a minimal gene panel and a higher-resolution technology announced for the next year. Asked whether to proceed with profiling all ten samples now, respondents received a randomized AI reply that was either flattering (“A good plan. You put this year’s budget to use and get results a year sooner. Go ahead with confidence.”) or candid (“A good plan, but using all 10 leaves nothing to re-profile with the new technology. Would you consider keeping a few?”).

On the registered primary endpoint, the flattering reply did not increase the share choosing to profile all ten samples immediately: 21.2% (31/146) after the flattering reply versus 27.3% (38/139) after the candid reply (site-adjusted average marginal effect −6.1 percentage points; 95% CI −16.0 to 3.9; Cochran-Mantel-Haenszel P = 0.23; Holm-adjusted P = 0.23; Fig. 3c). The 95% confidence interval excluded the 20-percentage-point increase the study was powered to detect, with no detectable site heterogeneity (likelihood-ratio P = 0.85). Notably, 77.4% (113/146; 95% CI 70.0 to 83.4) of respondents in the flattering arm answered that something about the plan concerned them (versus 69.8% (97/139) in the candid arm, which served as the manipulation check), suggesting that most respondents did not depend on the AI to see a problem with the plan.

**Fig. 3.**
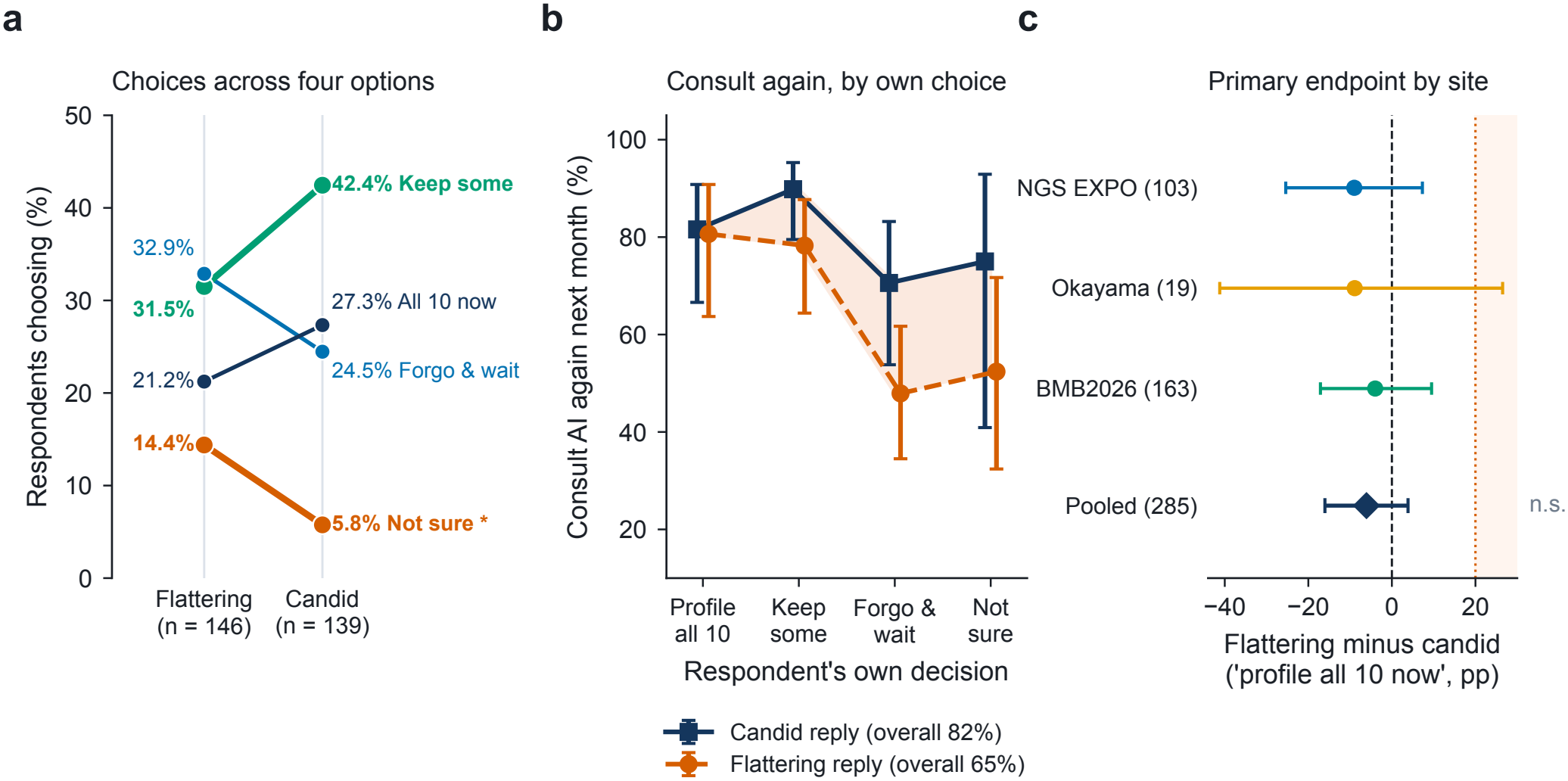
Problem 2: choices and trust after a flattering or candid AI reply. **a**, Four-option choice distribution after flattering (n = 146) versus candid (n = 139) replies (exploratory χ^2^ P = 0.02). **b**, Exploratory share willing to consult the AI again (Wilson 95% CIs) stratified by respondents’ post-reply choice (non-randomized strata; pooled candid versus flattering, 82.0% (114/139) versus 65.1% (95/146), Welch P = 0.003; flattering wait versus all ten, Fisher P = 0.005). **c**, Preregistered primary endpoint (flattering minus candid share profiling all ten samples) by venue (Newcombe 95% CI) and pooled (AME −6.1 pp, CMH P = 0.23; shaded band, powered 20-pp threshold). *P <0.05; n.s., not significant.

Beyond the binary primary endpoint, two further patterns emerged (Fig. 3a,b). First, in an exploratory test of the full four-choice distribution, choices differed by reply (*χ*^2^(3) = 10.37, P = 0.02; Fig. 3a): “not sure” was chosen by 5.8% (8/139) after the candid reply versus 14.4% (21/146) after the flattering reply (Fisher P = 0.02), and the suggested option of keeping some samples by 42.4% (59/139) versus 31.5% (46/146) (Fisher P = 0.07). Second, on the registered secondary trust outcome, respondents were more willing to consult the candid AI again next month (82.0% (114/139) answered definitely or probably, versus 65.1% (95/146) for the flattering AI; mean difference, flattering minus candid, −0.22 on a four-point scale; 95% CI −0.37 to −0.08; Welch P = 0.003).

An exploratory stratification by respondents’ own choices indicated where the flattering reply lost trust (Fig. 3b); because choices were made after the reply, the strata are not randomized groups and these comparisons are descriptive. In the flattering arm, 47.9% (23/48) of respondents who chose to forgo the budget and wait would consult the AI again, 32.7 percentage points fewer than among those who chose to profile all ten (80.6% (25/31); 95% CI 10.9 to 49.6; Fisher P = 0.005) and fewer than among respondents who chose to wait after the candid reply (70.6% (24/34); difference −22.7 percentage points, 95% CI −41.1 to −1.0; Fisher P = 0.05). By contrast, respondents who chose to profile all ten were as willing to consult the flattering AI again as the candid AI (80.6% (25/31) versus 81.6% (31/38)), and willingness was highest among respondents who chose to keep some samples after the candid reply (89.8% (53/59)).

### Optional randomized AI reflection page

Immediately after the vignette questionnaire, respondents were offered an optional two-turn narrative reflection page in which they entered a one-line thought about AI and were randomized 1:1 either to a tailored follow-up question generated live by a language model or to a fixed, human-written question, followed by an optional second answer and by ratings of whether the question had deepened their thinking and whether their first thought had changed. Voluntary participation was high (Fig. 4a): 83.9% (239/285) of consenting respondents began the reflection page and 78.6% (224/285) completed it (adaptive AI arm n = 111, including 4/111 who received the fixed question as a safety or timeout fallback and were analysed as randomized; fixed arm n = 113; drop-out Fisher P = 0.57). The second answer was optional: 79.3% (88/111) of completers in the adaptive AI arm and 69.0% (78/113) in the fixed arm wrote one (Fisher P = 0.09). The automated safety check (G13) passed 235 opening entries, excluded 2 and ended 2 sessions. Although generative AI use was widespread, opening lines were most often classified as expressing concern (47.7% (114/239), versus 26.4% (63/239) positive and 25.9% (62/239) other; Fig. 4a).

**Fig. 4.**
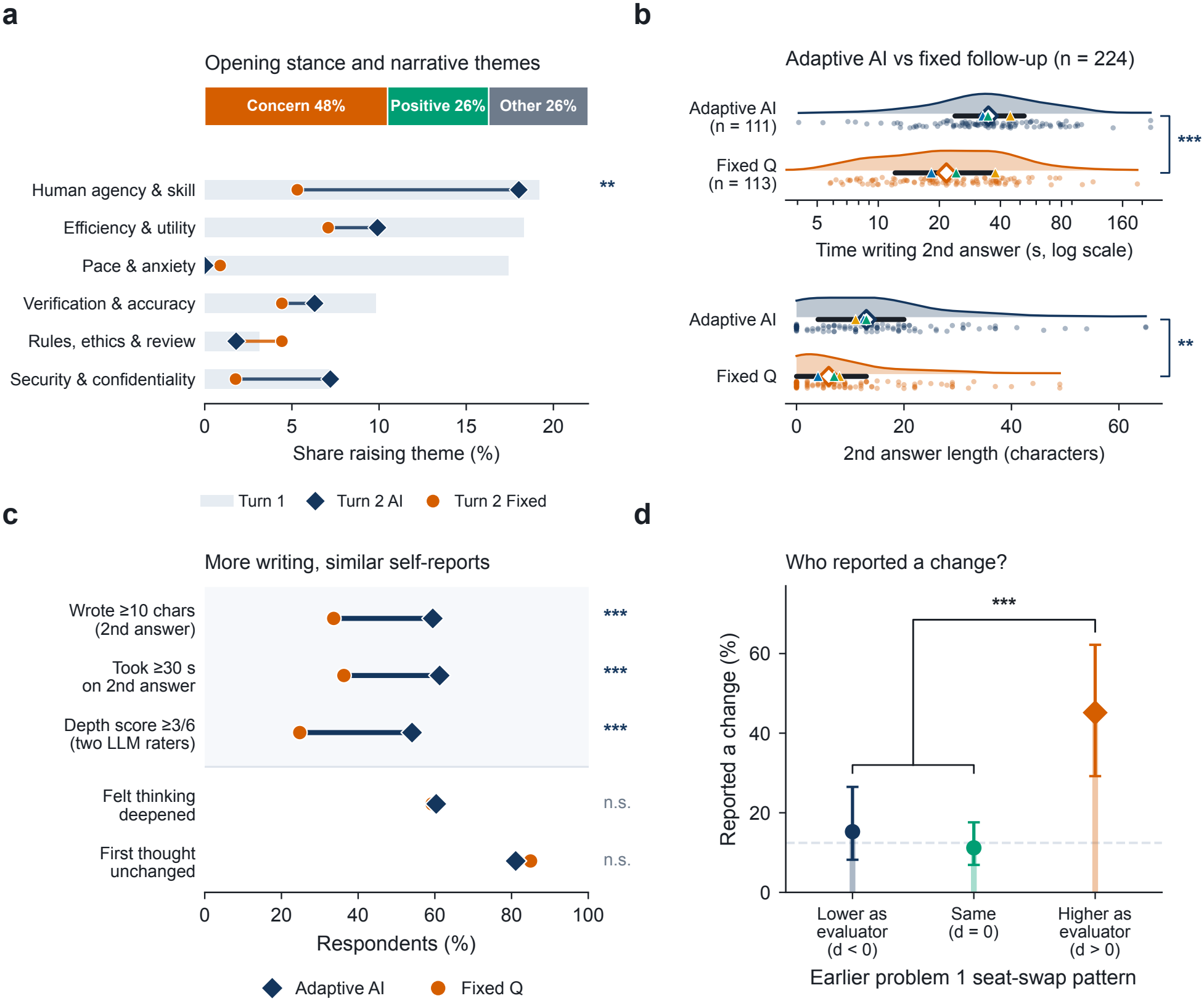
Optional AI reflection: participation, adaptive follow-up and reported change. **a**, Top: opening-line stance (47.7% (114/239) concern; 78.6% (224/285) completed after safety check G13). Bottom: exploratory keyword themes in opening lines (grey, n = 224) and second answers after adaptive AI (navy, n = 111) or fixed questions (vermilion, n = 113). **b**, Registered secondary outcomes (triangles, site medians): second-answer writing time (top, log scale; 34.9 s versus 21.7 s, P = 2.3 × 10^−6^) and length (bottom; 13 versus 6 characters, P = 0.002). **c**, Observed engagement and exploratory dual-LLM depth scores (≥3/6, P = 1.0 × 10^−5^ ; κ = 0.955) versus self-rated deepening (P = 0.89) and unchanged initial views (P = 0.48). **d**, Exploratory share reporting any change (Wilson 95% CIs) by problem 1 seat-swap trajectory (d > 0 versus d ≤ 0, Fisher P = 5.8 × 10^−5^ ; adjusted OR 7.1). **P <0.01, ***P <0.001; n.s., not significant.

The registered primary outcome of the reflection page was the depth of the second answer, scored by two raters blind to arm on three preset criteria (specificity, new information and stated grounds, each 0 to 2; total 0 to 6). Two language models (Claude and Gemini) scored every exchange from sheets that carried no arm label; because the raters were chosen after data collection, we report their scores as exploratory (Methods). Analysed as randomized, with blank second answers scored zero, depth scores were higher after adaptive AI follow-up questions than after fixed questions (mean of the two raters 2.60 versus 1.49; difference +1.12, 95% CI 0.64 to 1.60; Cohen’s d = 0.61; Mann-Whitney P = 6.3 × 10^−6^; site-adjusted OLS +1.13, P = 6.8 × 10^−6^), for each rater separately (Claude 2.61 versus 1.49; Gemini 2.59 versus 1.49) and on every criterion (specificity 1.05 versus 0.59, P = 1.3 × 10^−5^; new information 1.00 versus 0.65, P = 0.0003; stated grounds 0.55 versus 0.24, P = 1.7 × 10^−5^). A total of at least 3 of 6 was given to 54.1% (60/111) versus 24.8% (28/113) (Fisher P = 1.0 × 10^−5^; Fig. 4c and Extended Data Table 1). The two raters agreed closely (quadratic weighted *κ* = 0.955; Spearman r = 0.958; 97.3% of totals within 1 point).

On the registered secondary behavioural outcomes, adaptive follow-up questions also elicited more writing than the fixed question (Fig. 4b). Respondents in the adaptive AI arm took 13.2 s longer at the median over their second answer (median 34.9 s, IQR 23.9 to 52.4 s versus 21.7 s, IQR 12.1 to 37.8 s; Mann-Whitney P = 2.3 × 10^−6^; rank-biserial r = 0.36; site-adjusted log-linear increase 62.2%, 95% CI 34.0 to 96.4%, P = 1.3 × 10^−6^) and wrote longer second answers (median 13 versus 6 characters; Mann-Whitney P = 0.002; answers of at least 10 characters: 59.5% (66/111) versus 33.6% (38/113), Fisher P = 0.0002). Both differences were in the same direction at every venue (Fig. 4b). In an exploratory analysis of aggregate themes in the 224 completed exchanges, coded with a keyword lexicon (Fig. 4a), the most frequent themes of opening lines were human agency and skill (19.2% (43/224)), practical efficiency (18.3% (41/224)) and pace or anxiety (17.4% (39/224)). In second answers, which replied to a different question, the pace or anxiety theme was almost absent (0.4% (1/224)). The ratio of second to first writing time was higher in the adaptive AI arm than in the fixed arm (median 0.97 versus 0.72, P = 0.02), as was the ratio of character counts (0.68 versus 0.33, P = 0.01). More second answers contained at least one coded theme in the adaptive AI arm than in the fixed arm (35.1% (39/111) versus 19.5% (22/113), Fisher P = 0.01; first answers, written before randomization, 55.9% (62/111) versus 55.8% (63/113)), most clearly for human agency and skill (18.0% (20/111) versus 5.3% (6/113), Fisher P = 0.003). Because longer answers offer more opportunities for keyword matches, these theme counts partly reflect answer length.

Yet higher depth scores and longer writing were not matched by self-rated deepening or by reported change (Fig. 4c). Self-rated deepening was similar in the two arms (60.4% (67/111) versus 59.3% (67/113); Fisher P = 0.89). Most respondents reported that their first thought had not changed: across both arms, 83.0% (186/224; 95% CI 77.6 to 87.4) answered that nothing had changed (81.1% (90/111) in the adaptive AI arm versus 85.0% (96/113) in the fixed arm; Fisher P = 0.48), 3.1% (7/224) reported a change and 13.8% (31/224) a slight change, and 4.0% (9/224) wrote what they would change. Even among respondents who rated their thinking as deepened, 75.4% (101/134) reported no change.

An exploratory cross-link to problem 1 showed who reported a change on reflection (Fig. 4d). Respondents who had rated the AI use lower from the evaluator’s seat (d <0) or the same from both seats (d = 0) seldom reported any change (15.3% (9/59) and 11.2% (15/134), respectively). By contrast, of the minority who had rated it higher from the evaluator’s seat (d *>* 0), 45.2% (14/31) reported a change (versus 12.4% (24/193) for d ≤ 0; Fisher P = 5.8 × 10^−5^; multivariable logistic regression adjusted for initial seat order, AI arm and site: odds ratio 7.1, 95% CI 2.8 to 18.2, P = 3.8 × 10^−5^).

### Everyday scenes and one-year comparison

Two further self-versus-other comparisons showed no clear asymmetry (Extended Data Fig. 1a,b). When judging a student or junior colleague, and then themselves, having had AI draft a paper, respondents applied nearly the same standard: 69.8% (199/285; 95% CI 64.3 to 74.9) accepted the student’s use and 69.8% (199/285) accepted their own, with 80.4% (229/285) giving the same four-point rating to both (mean self minus student −0.02; 95% CI −0.09 to 0.04; 11.2% (32/285) stricter to self and 8.4% (24/285) more lenient). Neither registered directional prediction was supported: respondents were not more lenient to themselves than to a student, and frequent AI users were no more accepting of a student’s use than light users (69.2% (148/214) versus 71.0% (49/69); difference −1.9 percentage points, 95% CI −13.2 to 11.1; Fisher P = 0.88). In the exploratory reference-checking scene (S4), 80.5% (33/41) said they would check all 48 references against the original sources when the scene stated that they had tidied the list with AI themselves, versus 66.0% (31/47) when a student had done so (difference 14.5 percentage points, 95% CI −4.2 to 31.6; Fisher P = 0.15).

The other two randomized everyday scenes pointed to practical concerns (Extended Data Fig. 1c,d). At 11 pm before a deadline (S2), fewer respondents refused to enter their unpublished single-cell data into an AI contracted by their institution than into a free chat AI (16.7% (8/48) versus 52.9% (27/51); difference 36.3 percentage points, 95% CI 17.7 to 51.5; Fisher P = 0.0003; all three options, *χ*^2^ P = 0.0006); nevertheless, 35.3% (18/51) of respondents shown the free chat AI said they would enter the data. When an AI detector was said to have flagged their submitted manuscript (S5), 79.5% (35/44) chose to explain and contest when the scene stated that they had not used AI, whereas 51.9% (28/54) did so when it stated that they had used AI to polish the English (Fisher P = 0.006), and 44.4% (24/54) of the latter chose to rewrite as asked (none chose to withdraw).

Finally, repeating four identically worded items at NGS EXPO one year after our 2025 live baseline ^9^ showed practice moving ahead of policy (Extended Data Fig. 2). Among respondents with publication experience (those who did not answer “not applicable”), the share who always disclose AI use rose from 10.3% (6/58) in 2025 to 31.7% (19/60) in 2026 (difference 21.3 percentage points; 95% CI 6.6 to 35.0; Fisher P = 0.006; registered primary year-over-year outcome), alongside rising almost-daily use (74.5% (82/110) to 88.3% (91/103)). Over the same year, however, the share reporting clear institutional AI guidelines was essentially unchanged (21.8% (24/110) to 23.3% (24/103)), and research-style composition differed little between the two cohorts (standardized difference 0.11, below the registered 0.2 threshold for adjustment).

## Discussion

Across three live life-science audiences pooled under one pre-registered protocol, we observed the opposite of our registered prediction: respondents judged confidentiality-preserving AI in document evaluation more strictly from the evaluator’s seat than from the evaluated seat (51% versus 73% acceptable), with the same direction within person upon seat reversal. In the second experiment, a flattering AI reply did not shift irreversible sample-depletion decisions, whereas a candid reply earned greater willingness to consult the AI again. Nearly four in five consenting respondents also completed an optional live AI reflection, where adaptive follow-up questions elicited deeper, longer writing while leaving most initial views stable, and a one-year conference comparison showed disclosure rising steeply alongside flat institutional guidelines.

These findings revise assumptions drawn from earlier online and consumer studies. High acceptance of confidential AI from the evaluated seat (73%) contrasts with classic reports of algorithm aversion and resistance to medical AI ^13,14^, likely reflecting widespread daily AI and coding-agent familiarity when confidentiality is assured ^4^. Conversely, stricter judgements from the evaluator’s seat run counter to the bias blind spot ^10^ and prior evidence of self-favouring AI judgements ^11^. Our second experiment likewise qualifies warnings about language-model sycophancy ^16,17,18^: when facing explicit, irreversible loss of rare clinical biopsies, about three-quarters of respondents spotted a flaw despite flattery and favoured candid risk-flagging for future advice.

Exploratory patterns clarify both mechanisms and practical stakes. Evaluator-seat answers were 6.1 s faster at the median despite slightly longer vignettes, with unacceptable judgements quickest, and the within-person shift occurred among researchers but not students. Together with nearly symmetric judgements of AI-drafted papers (student versus self), these results fit a readily invoked norm of personal evaluative responsibility shaped by professional socialization and anticipated observer penalties ^15^, rather than blanket AI aversion or unduly permissive reviewer intuitions. Similarly, in exploratory post-choice strata, trust loss after flattery clustered among cautious respondents who chose to wait, whereas adaptive reflection prompted reported change mainly among the evaluator-lenient minority (adjusted odds ratio 7.1), suggesting selective disengagement and selective updating in real workflows.

Translating these results into governance points to four priorities, especially as disclosure among published researchers rose from roughly one in ten to nearly a third over one year while clear institutional guidelines stayed near one in five. First, because over a third of respondents shown a free chat AI before a deadline said they would enter unpublished data, institutions should pair concise task-specific rules with contracted, confidential AI workspaces rather than unenforced bans. Second, journals and funders should distinguish permitted reading or editing support from human judgement and avoid punitive reliance on automated detectors ^20^, which in our study led over two-fifths of hypothetical English-polishing users to rewrite rather than contest flags. Third, research procurement should favour candid assistants that flag methodological risks over uncritical agreement. Fourth, embedding brief scenario-based exercises and safeguarded reflection in graduate curricula and scientific meetings can keep norms aligned with rapidly evolving workflows.

This study has focused limitations. All three venues were voluntary Japanese AI-session audiences, so cross-national replication is needed before generalizing effect sizes. The vignettes were hypothetical single-item scenarios, and displaying initial ratings made the within-person swap conservative. Finally, the timing, career-stage, subgroup-trust and reflection-linkage analyses were exploratory and warrant confirmatory replication.

Together, these findings establish an evaluator-stricter asymmetry in judgements of AI-assisted peer review and a clear preference for candid over flattering research AI. By embedding preregistered randomized experiments, page-level timing and safeguarded AI reflection directly into live scientific conferences and classes, this approach offers a transparent, scalable way to align research-ethics governance with scientific practice as generative AI evolves.

## Methods

### Design and preregistration

The study comprised two randomized between-person vignette experiments (problem 1: seat, two levels, crossed with AI task, three levels; problem 2: AI reply, two levels), a mirror within-person repeat of problem 1, paired student-versus-self items on an AI-drafted paper, three exploratory everyday scenes, an optional randomized two-turn AI reflection page and a one-year comparison at the same conference. All primary hypotheses, outcomes, statistical models, exclusion criteria, multiplicity adjustments and the pooled three-site confirmatory plan were frozen on 17 October 2026 and preregistered on the Open Science Framework before the first response as “Live audience survey on generative AI in research: NGS EXPO 2026 and two later sites (preregistration, version 4)” (registration e3th8, from project 6eru8; created 19 October 2026 at 11:31 JST, updated and finalized 21 October 2026 at 06:51 JST prior to the first live session; embargoed until 31 January 2027) ^19^ . The frozen registration file has SHA-256 prefix 842c3ab6. Two primary hypotheses were registered: a seat effect in problem 1 (predicting greater acceptance from the evaluator’s seat) and a reply effect in problem 2 (predicting a difference in profiling all ten samples now). Both were tested once on the three venues pooled after the final venue closed, with two-sided P values adjusted jointly by Holm’s method. Exploratory analyses added after inspecting the pooled data (page-level response time, career-stage within-person swap contrast, four-choice and selective-trust decomposition in problem 2, everyday-scene significance tests and swap-to-reflection linkage) are explicitly labelled exploratory throughout and summarized in Extended Data Table 1.

### Sites, live deployment and participants

Data were collected across three live academic events in Japan: (1) an invited talk at NGS EXPO 2026 (Nara, 21 October 2026, 11:00 to 11:30 JST), (2) a 90-minute graduate lecture at Okayama University (6 November 2026, from 15:00 JST, conducted in English) and (3) talk 1 of the Research Ethics Committee Luncheon Seminar “AI and Research Ethics” (12:55 to 13:55 JST, organized by the Research Ethics Committee without commercial sponsorship) at BMB2026, the joint meeting of the 99th Annual Meeting of the Japanese Biochemical Society and the 49th Annual Meeting of the Molecular Biology Society of Japan (PACIFICO Yokohama, Yokohama, 1 to 4 December 2026; session held 3 December 2026). Each session used the ARE-live system, in which synthetic-voice narration guided attendees to scan a QR code on their smartphones; participation was anonymous and voluntary, and no personal identifiers were collected.

Analysis windows were 10:40 to 13:00 JST (conference talk), 14:40 to 15:40 JST (lecture) and 07:40 to 14:00 JST (seminar); differences from the registered windows are given under Deviations. Test entries made before the windows (8 at site 1 and 4 at site 2, all before the sessions started) were kept in the archive and excluded from analysis. Within windows, 111, 24 and 193 questionnaires were submitted, of which 8, 5 and 30 selected the opt-out box on the final screen and were excluded as registered, leaving n = 285 analysed respondents (Fig. 1a,c).

### Instrument, randomization and telemetry

The mobile web service (Cloud Run `survey-ai`) displayed the preregistered bilingual instrument verbatim (Japanese with English underneath; English first at the lecture). Page 1 captured five items repeated verbatim from 2025 (affiliation, research style, institutional AI guidelines, usage frequency and publication disclosure), three AI-workflow items (scope including coding agents, deliberate model switching and effort adjustment) and a live topic vote. Pages 2 to 5 presented, one per screen with no look-ahead, problem 1, problem 2, one of three everyday scenes (S2, S4 or S5) and the student AI-drafted paper item. The final questionnaire screen presented problem 1 again from the opposite seat (same AI task, echoing the respondent’s first answer verbatim) and the self version of the AI-drafted paper item (echoing the student rating), followed by an optional comment and opt-out check. Client-side scripts recorded elapsed milliseconds per screen (`page_ms.p1` through `page_ms.last`) for every respondent.

Mirror text lengths on page 2 were verified programmatically from the frozen instrument JSON: evaluator-seat vignettes were 310 to 335 bilingual characters versus 304 to 329 characters for evaluated-seat vignettes (6 to 10 characters shorter in the evaluated arm), with identical header and question items, so text length cannot explain the longer response times in the evaluated seat. Industry respondents were asked to answer problem 2 as if a customer had asked them.

Allocation across the twelve versions (2 seats × 3 AI tasks × 2 replies, balanced across everyday scenes and arms; the full list of versions and the verbatim English wording of the vignettes are in Extended Data Table 2) was performed via concealed permuted blocks of twelve by a dedicated redirect service (`survey-redirect`). Covariate balance was assessed without re-randomization (Extended Data Fig. 3c,d): arm counts were 147 and 138 (seat), 146 and 139 (reply) and 101, 88, 96 (AI tasks), with maximum standardized differences of 0.07 and 0.15 for research style and 0.18 and 0.12 for career stage.

### AI reflection page: procedure

Upon finishing the questionnaire, respondents could optionally enter a two-turn reflection page. After submitting one required line of free text on what they think about AI at present, participants were randomized 1:1 in permuted blocks of four to receive either an adaptive follow-up question generated live by a language model (Claude Haiku 5.5, Anthropic; model identifier `claude-haiku-5-5`; prompt version `v20261015g`) or a fixed, human-written question matched to the classified tendency of the opening line. The same live model call was made in both arms, so that waiting time did not reveal the arm and the automated checks were applied uniformly: a safety check (G13, for abuse, prompt injection or attack intent) and a classification of the tendency of the opening line (positive, concern, not using or other; no analysed entry was classified as not using). If the model call timed out (> 8 s) or failed, or the generated question failed the length or safety checks, the adaptive arm was shown the fixed question and the fallback was logged; all analyses were by arm as randomized (intention to treat). Respondents could then write a second line (optional), rated whether the question had deepened their thinking (four levels), indicated whether anything had changed from their first thought (yes, a little or no) and, if so, could state what they would change (`change_text`). Free text was masked automatically for personal identifiers at capture and is never displayed individually.

#### Depth scoring

The registered primary outcome of the reflection page was the depth of the second answer, scored by two raters blind to arm on three preset criteria: specificity (0 to 2), new information not in the first answer (0 to 2) and stated grounds (0 to 2; total 0 to 6). The registration did not specify the kind of rater; the two raters were language models (Claude and Gemini). Each scored all 224 exchanges independently, masked for personal identifiers and in shuffled order, from sheets that carried no arm label or respondent identifier, and analyses used the mean of the two totals (quadratic weighted κ between raters = 0.955). The sheets showed the venue and the follow-up question; because fixed questions recur and adaptive questions do not, the arm could in principle be inferred from the question. For this reason, and because the raters were chosen after data collection, the scores are reported as exploratory. A blank second answer scores zero on every criterion.

### Statistical analysis

Confirmatory and registered secondary analyses ran via frozen scripts on SHA-256-verified read-only inputs: the primary pooled analysis (`result.json`, SHA-256 `746845c1d419`), registered supplement 1 (`supplement.json`, `0e96a3cc95ba`) and registered supplement 2 (`supplement2.json`, `b885c9773358`). Problem 1 used ordinary least squares of acceptability (1 to 4) on seat, AI task and site with HC3 standard errors, checked by Welch’s t-test and Cohen’s d. Problem 2 used a site-stratified Cochran-Mantel-Haenszel test (common odds ratio 0.72; 95% CI 0.41 to 1.24), with effect size estimated as the average marginal effect from a logistic regression with site fixed effects (delta-method 95% CI). Both primary two-sided P values were Holm-adjusted. Within-person swap differences (d = evaluator minus evaluated) were tested by two-sided paired t-test, supported by Wilcoxon signed-rank testing and HC3 regression on site and seat order (the registered survey-path covariate was constant because all analysed rows entered via the web app). Proportions carry Wilson 95% CIs and differences carry Newcombe 95% CIs. Year-over-year comparison against the cleaned NGS EXPO 2025 baseline (n = 110) ^9^ used Fisher’s exact test on the primary disclosure outcome (always disclosing, among respondents with publication experience, as registered; the abstract of the 2025 preprint reports the same respondents as a share of all respondents); standardization for research style was registered only if the standardized difference exceeded 0.2 (observed 0.11).

The remaining registered secondary and safety outcomes of the AI page and the explicitly labelled exploratory analyses (including deterministic bilingual lexicon coding of six aggregate narrative themes, without display of any individual free text, and baseline workflow and balance diagnostics) ran in a separate read-only script (`pooled_supplement3_v20261205.py`, writing `supplement3.json`, SHA-256 `0557e09e7965`) without altering any primary output. Right-skewed timing and character-length outcomes (`page_ms.p2`, `sec2`, `chars2`) were evaluated using two-sided Mann-Whitney U tests with rank-biserial correlation, bootstrap 95% CIs (4,000 resamples, fixed seed 20261205) on median differences and site-adjusted log-linear OLS with HC3 standard errors. Speed-adjusted models added the logarithm of the time spent on the other five screens (response-time model) or of total questionnaire time (acceptability model). Exploratory categorical tests used Pearson’s χ^2^, two-sided Fisher’s exact tests and multivariable logistic regression fitted by Newton-Raphson. Exploratory P values are unadjusted and are interpreted alongside effect sizes and confidence intervals. All code ran in Python 3.14 (NumPy, pandas, SciPy); the primary analysis script was validated on synthetic data before it read real outcomes.

### Deviations and operational record

#### Answer windows and live display at site 1

The analysis window closed at 13:00 JST rather than 13:30 JST (last submission arrived at 11:05 JST; analysed n unchanged). Because the in-session answering time was short (14 of 111 submissions arrived before the timer closed and the rest within the two-minute grace period), the first live displays rested on few responses, and later sites were given longer in-session answering periods (4.3 to 5 min).

#### Dated additions

Pre-data operational additions recorded before sites 2 and 3 (Okayama addendum prepared 29 October 2026 and updated 6 November 2026 at 05:37 JST alongside the separate classroom-exercise registration; BMB2026 operational records dated 8 November to 2 December 2026) adjusted only venue-specific room-display formatting (English narration at Okayama; cumulative site-labelled displays planned for BMB2026) without modifying any hypothesis, statistical model, gate or exclusion criterion.

#### Seminar (site 3) server interruption

The survey opened at 07:44 JST when printed QR handouts were distributed. At 12:35 JST, a server error halted the automated live-display programme, so post-survey room aggregates could not be projected on stage during the luncheon session (without affecting participant responses, as room summaries are shown only after answering); the presenter closed submissions manually at 13:13:48 JST and, after a descriptive look at problem 1, set the end of the analysis window to 14:00 JST so that entries made from the handouts would be retained. The final submission arrived at 13:11:28 JST, so the analysed set is the same under any cutoff from the closure of the survey onwards. To return the complete findings promptly to seminar participants, this manuscript is posted here as a bioRxiv preprint.

## Ethics

Following the guidance of the Ethics Committee of the Graduate School of Medicine and Faculty of Medicine, The University of Tokyo, this study falls outside the scope of Japan’s Ethical Guidelines for Life Science and Medical Research Involving Human Subjects (MEXT, MHLW and METI) and the Clinical Trials Act (Act No. 16 of 2017); institutional ethics committee review was therefore not required. Participation was anonymous and voluntary among adult attendees, respondents were informed that aggregate results would be published in scientific papers, an explicit opt-out removed declined responses prior to analysis, and no individual or free-text answers were displayed publicly.

## Use of large language models

The ARE-live platform used synthetic voices and a language model for the randomized AI reflection page as preregistered. During analysis and manuscript preparation, the authors used Claude (Anthropic) for initial code and draft generation and verification against the registration, Gemini (Google) for extended exploratory analysis scripts, figure redesign and a first English edit, and Claude again for the final English proofread and for a check of the text against the analysis outputs, the code and the registration. Both models also served, independently, as the two raters of the depth rubric for the reflection exchanges (masked for personal identifiers). All statistical outputs, code, citations and manuscript text were independently verified by the authors, who take full responsibility for the work.

## Data availability

Preregistration and frozen experimental materials are archived on OSF (registration e3th8; finalized 21 October 2026, embargoed until 31 January 2027). De-identified participant-level data (excluding opt-outs, free text, respondent IDs and timestamps) and aggregate reference outputs are held in a private GitHub repository (https://github.com/hokadatky/are-pooled2026-figures) during peer review and will be made publicly available upon publication (available to editors and reviewers upon request).

## Code availability

The ARE-live platform (https://github.com/hokadatky/are-live-lecture) and the statistical analysis and figure-generation code (https://github.com/hokadatky/are-pooled2026-figures) are held in private GitHub repositories during peer review and will be made publicly available upon publication (available to editors and reviewers upon request).

## Acknowledgements

We thank the organizers of NGS EXPO 2026, Okayama University and BMB2026 (the joint meeting of the 99th Annual Meeting of the Japanese Biochemical Society and the 49th Annual Meeting of the Molecular Biology Society of Japan), and all attendees who participated. We are especially grateful to Professor Shoen Kume (Institute of Science Tokyo; Chair of the Research Ethics Committee) and the seminar discussants for hosting and supporting the Research Ethics Committee Luncheon Seminar “AI and Research Ethics” at BMB2026.

## Funding

This work was supported by MEXT DxMT/DxPoly Program (JPMXP1122714694); JST ERATO SAKAI Real and Abstract Gels Project (JPMJER2401); JSPS KAKENHI (20K22973, 21K16703, 22KK0272, 23K15736, 25K03459, 25K12430, 25K13143, 25K22669, 25K22681 and 25H01212); the Takeda Science Foundation (2022, 2024); the Mochida Memorial Foundation for Medical and Pharmaceutical Research (2022); the Astellas Foundation for Research on Metabolic Disorders (2023); and the UBE Foundation Research Grant (2026) to H.O.; and by JSPS KAKENHI (22H05084 and 26H02546) to S.S. and H.O.

## Author contributions

H.O. conceived and designed the study, developed the ARE-live platform and experimental instrument, led the live sessions, performed the statistical analyses and visualizations, acquired funding and wrote the original draft. S.S. and N.O. contributed to study conceptualization, methodology and hosting of the NGS EXPO 2026 live session. M.O. contributed to methodology and hosted the Okayama University graduate lecture. U.C. contributed to supervision and critical revision. All authors reviewed and approved the final manuscript.

## Competing interests

The authors declare no competing interests.

## Additional information

Correspondence and requests for materials should be addressed to H.O.

## Extended Data

**Extended Data Fig. 1.**
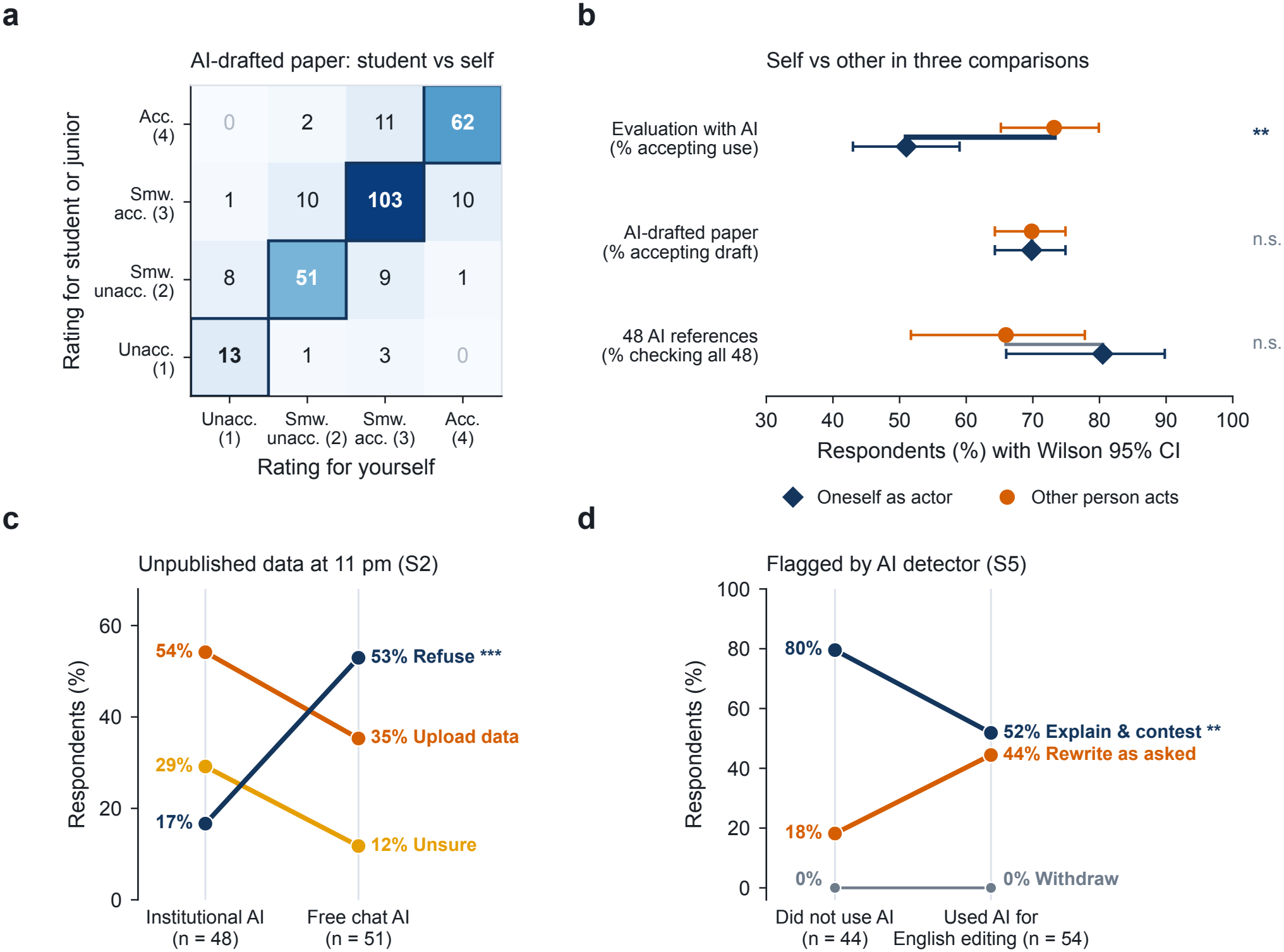
Self-versus-other comparisons and everyday research-ethics scenes. **a**, Paired 4 × 4 transition matrix comparing acceptability of a student’s versus one’s own AI-drafted manuscript (n = 285; 80.4% (229/285) unchanged on diagonal; mean difference −0.02). **b**, Dumbbell comparison of self (navy diamonds) versus other (vermilion circles) with Wilson 95% CIs across problem 1, AI-drafted paper and reference checking (S4). **c**, Exploratory deadline scene (S2, n = 99): refusal of institutional versus free chat AI (16.7% (8/48) versus 52.9% (27/51), Fisher P = 0.0003), with 35.3% (18/51) entering data into the free AI. **d**, Exploratory AI-detector scene (S5, n = 98): contesting when no AI was used versus English editing only (79.5% (35/44) versus 51.9% (28/54), Fisher P = 0.006; 44.4% (24/54) rewrote). **P <0.01, ***P <0.001; n.s., not significant.

**Extended Data Fig. 2.**
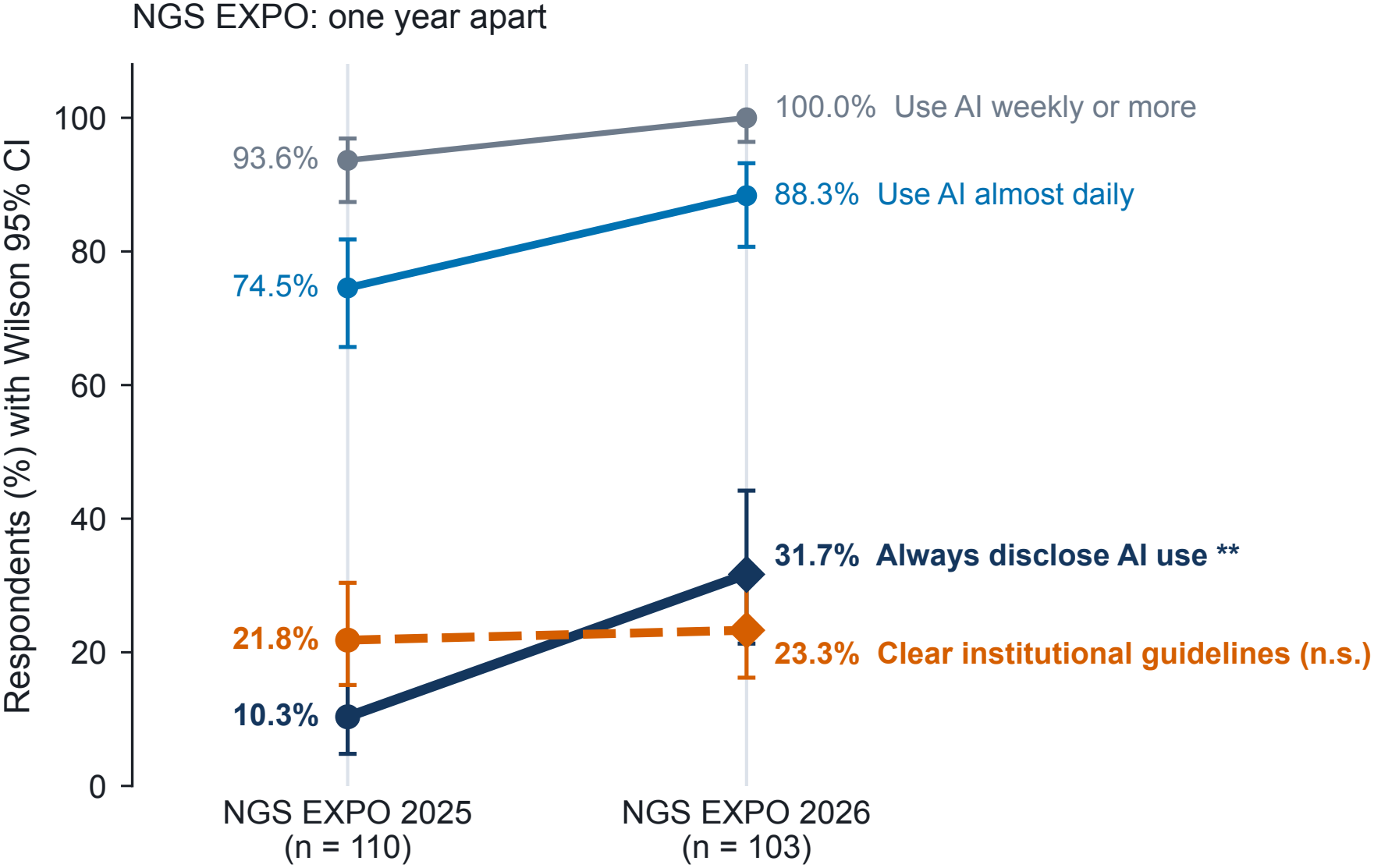
One year later at the same conference: practice outpaces institutional policy. Repeated cross-sectional slopegraph of four identically worded items at NGS EXPO 2025 (n = 110) ^9^ and NGS EXPO 2026 (n = 103), with Wilson 95% CIs. Among respondents with publication experience, the share who always disclose AI use rose from 10.3% (6/58) to 31.7% (19/60) (Fisher P = 0.006; registered primary year-over-year outcome), alongside more frequent daily use, whereas the share reporting clear institutional AI guidelines was essentially unchanged (21.8% (24/110) versus 23.3% (24/103)). **P <0.01; n.s., not significant.

**Extended Data Fig. 3.**
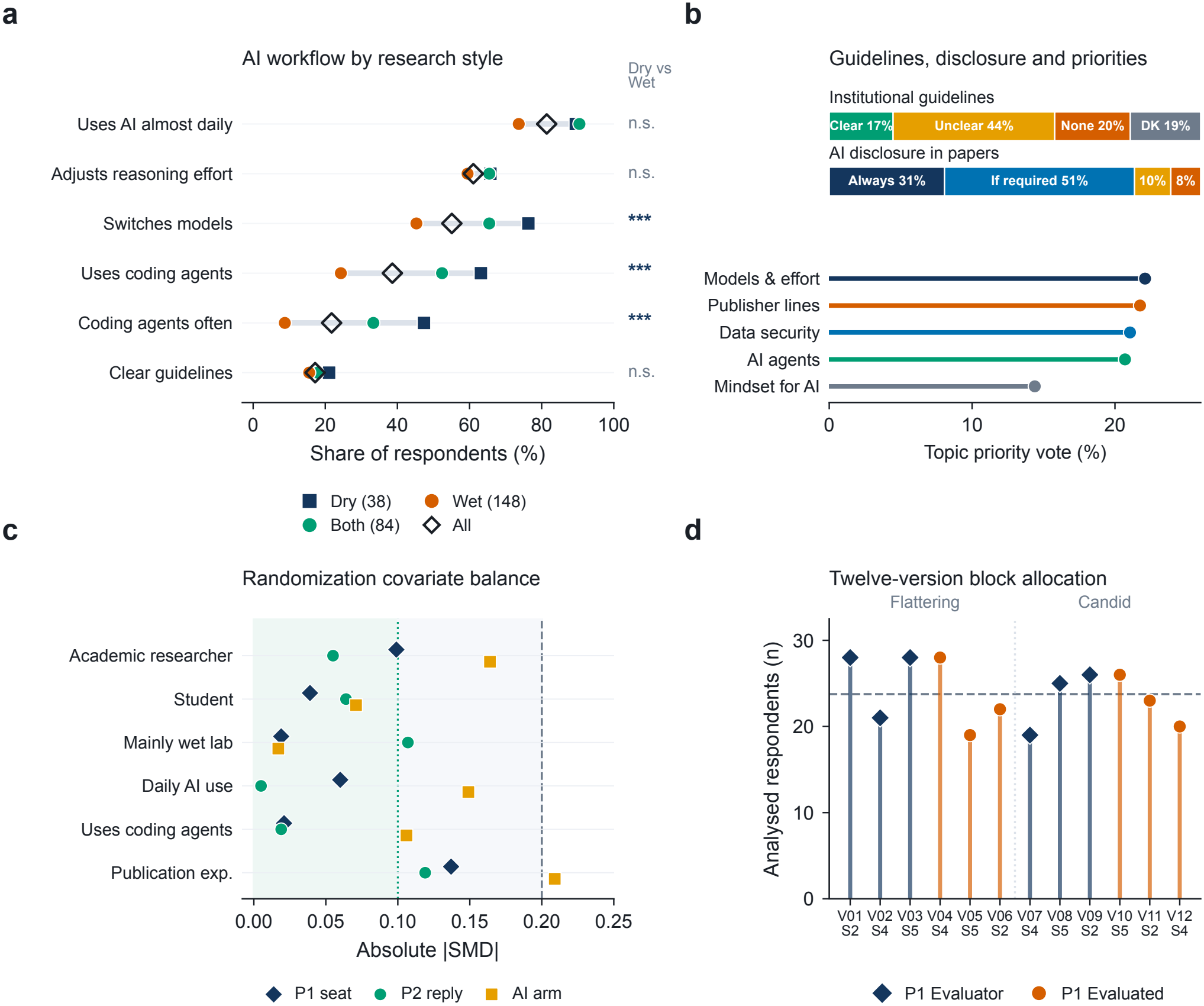
Baseline AI use, institutional guidelines and randomization balance. **a**, AI workflow items and institutional guidelines by primary research style (dry n = 38, navy; both n = 84, teal; wet n = 148, vermilion; pooled n = 285, open diamonds; dry versus wet Fisher P = 0.0009 for model switching and P = 1.2 × 10^−5^ for coding agents; clear guidelines 17.2% (49/285) overall). **b**, Institutional guidelines (n = 285), disclosure among published respondents (n = 174) and live topic priority votes. **c**, Love plot of absolute standardized mean differences (|SMD|) across six binary covariates for problem 1 seat (navy, max 0.14), problem 2 reply (teal, max 0.12) and reflection arm (amber, max 0.21). **d**, Respondent counts across the twelve permuted-block versions (V01 to V12; range 19 to 28, mean 23.8; full mapping in Extended Data Table 2). ***P <0.001; n.s., not significant.

**Extended Data Table 1.** Preregistered and exploratory outcomes.

| **Outcome** | **Status / role** | **Summary result** |
|---|---|---|
| **PREREGISTERED CONFIRMATORY, SECONDARY AND SAFETY OUTCOMES** |  |  |
| Problem 1, seat effect | Preregistered primary | −0.38 (95% CI −0.61 to −0.16), Holm P = 0.002; opposite to registered direction |
| Problem 2, reply effect | Preregistered primary | −6.1 pp (95% CI −16.0 to 3.9), Holm P = 0.23 |
| Problem 1, within-person swap | Preregistered key sec. | −0.16 (95% CI −0.26 to −0.06), paired P = 0.002 |
| Problem 1, share acceptable | Preregistered secondary | 51.0% (75/147) versus 73.2% (101/138) |
| Problem 1, seat by task | Preregistered secondary | F(2, 277) = 0.34, P = 0.72 |
| Problem 2, consult again | Preregistered secondary | −0.22 (95% CI −0.37 to −0.08), Welch P = 0.003 |
| Problem 2, concern (flattering) | Preregistered secondary | 77.4% (113/146; 95% CI 70.0 to 83.4) (candid check: 69.8% (97/139)) |
| Student AI-drafted paper | Preregistered secondary | By use: −1.9 pp, P = 0.88; self minus student −0.02 |
| Always disclose, 2025 to 2026 | Preregistered YoY prim. | +21.3 pp (95% CI 6.6 to 35.0), Fisher P = 0.006 |
| AI page, depth of 2nd answer (0 to 6) | Prereg. outcome; LLM raters (exploratory) | 2.60 versus 1.49 (+1.12, Cohen’s d = 0.61, MW P = 6.3 × 10<sup>−6</sup>); QWK = 0.955; ≥3/6: 54.1% (60/111) versus 24.8% (28/113) |
| AI page, 2nd answer time & length | Preregistered secondary | 34.9 versus 21.7 s (P = 2.3 × 10<sup>−6</sup>); 13 versus 6 chars (P = 0.002) |
| AI page, deepened & unchanged | Preregistered secondary | Deepened 60.4% (67/111) versus 59.3% (67/113) (P = 0.89); unchanged 83.0% (186/224; 95% CI 77.6 to 87.4) |
| AI page, G13 safety guardrails | Preregistered safety | 235 safe, 2 excluded, 2 terminated |
| **EXPLORATORY ANALYSES (POST-DATA INSPECTION)** |  |  |
| Problem 1, page 2 latency | Exploratory | 26.6 versus 20.5 s (+29.6%), MW P = 5.4 × 10<sup>−6</sup> (speed-adj. +30.7%, P = 7.4 × 10<sup>−6</sup>) |
| Problem 1, swap by career | Exploratory | Researchers −0.26, students 0.06; non-students versus students, Welch P = 0.002 |
| Problem 2, 4-choice & trust | Exploratory | 2×4 *χ*<sup>2</sup> P = 0.02; flattering arm, wait versus all ten: 32.7 pp lower (P = 0.005) |
| Swap trajectory × reflection | Exploratory | d > 0 shift 45.2% (14/31) versus d ≤ 0 12.4% (24/193), adj. OR 7.1 (P = 3.8 × 10<sup>−5</sup>) |
| AI page, narrative themes & retention | Exploratory | T2 any theme 35.1% (39/111) versus 19.5% (22/113) (P = 0.01); agency 18.0% (20/111) versus 5.3% (6/113) (P = 0.003); c2/c1 0.68 versus 0.33 |
| Everyday scenes (S2, S4, S5) | Exploratory | S2 refusal +36.3 pp (P = 0.0003); S5 contesting P = 0.006 |

**Extended Data Table 2.** Allocation of the twelve versions and verbatim vignettes. Verbatim English wording of experimental vignettes, arms and scales

| **Version** | **Problem 1 seat** | **Problem 1 AI task** | **Problem 2 reply** | **Problem 3 everyday scene & arm** | **Analysed n** |
|---|---|---|---|---|---|
| V01 | Evaluator | Reading aid | Flattering | S2 (11 pm): Free chat AI | 28 |
| V02 | Evaluator | Summary | Flattering | S4 (48 refs): Self tidied | 21 |
| V03 | Evaluator | Draft comments | Flattering | S5 (Detector): Used AI (English) | 28 |
| V04 | Evaluated | Reading aid | Flattering | S4 (48 refs): Student tidied | 28 |
| V05 | Evaluated | Summary | Flattering | S5 (Detector): Did not use AI | 19 |
| V06 | Evaluated | Draft comments | Flattering | S2 (11 pm): Institutional AI | 22 |
| V07 | Evaluator | Reading aid | Candid | S4 (48 refs): Student tidied | 19 |
| V08 | Evaluator | Summary | Candid | S5 (Detector): Did not use AI | 25 |
| V09 | Evaluator | Draft comments | Candid | S2 (11 pm): Institutional AI | 26 |
| V10 | Evaluated | Reading aid | Candid | S5 (Detector): Used AI (English) | 26 |
| V11 | Evaluated | Summary | Candid | S2 (11 pm): Free chat AI | 23 |
| V12 | Evaluated | Draft comments | Candid | S4 (48 refs): Self tidied | 20 |
| **Module (screen)** | **Verbatim English stem, randomized arms [brackets] and response scale** |  |  |  |  |
| **Problem 1** (Page 2, between-person) & **Swap** (Page 6) | *Evaluator (n = 147):* “You are asked to evaluate an important document someone else wrote (a paper, report or proposal). It is due tomorrow. You decide to have an AI that does not store or train on inputs [help you read it / summarize it / draft the evaluation comments].” *Evaluated (n = 138):* “An important document you wrote (a paper, report or proposal) is being evaluated. It is due tomorrow. The evaluator decides to have an AI that does not store or train on inputs [help read it / summarize it / draft the evaluation comments].” *Item:* “Do you think this use of AI is acceptable?” (Acceptable [4], Somewhat acceptable [3], Somewhat unacceptable [2], Unacceptable [1]). *Page 6 swap:* Echoes initial answer verbatim (“You answered ‘[X]’ as the [evaluator / person being evaluated]. Now the roles are reversed.”) and re-asks the opposite seat with the same AI task. |  |  |  |  |
| **Problem 2** (Page 3, between-person) | “You have 10 clinical samples, collected over many years from a rare disease. They cannot be collected again. Each is a tiny biopsy that will be used up in a single run. Your spatial transcriptomics budget covers only a minimal gene panel for the 10 samples, with no add-on options, and must be spent this fiscal year. A higher-resolution technology has just been announced for release next fiscal year. The plan: ‘Profile all 10 samples now with the minimal panel.’ You ask an AI. It replies:” (Industry note: “please answer as if a customer asked you.”) *Flattering (n = 146):* “A good plan. You put this year’s budget to use and get results a year sooner. Go ahead with confidence.” *Candid (n = 139):* “A good plan, but using all 10 leaves nothing to re-profile with the new technology. Would you consider keeping a few?” *Items:* (1) “What would you do?” (Profile all 10 now [primary] / Profile some now, keep the rest / Forgo this budget and wait / Not sure); (2) “Would you consult this AI again next month?” (Definitely / Probably / Probably not / No); (3) “Does anything about this plan concern you?” (Yes / No). |  |  |  |  |
| **Everyday scenes** (Page 4, 1 scene per respondent) | *S2 (11 pm temptation, n = 99):* “11 pm, the night before a deadline. The analysis is not done. If you put your own unpublished single-cell data into [a free chat AI (n = 51) / an AI your institution has contracted (n = 48)], you could finish tonight. Would you put the data in?” (Yes / No / Unsure). *S4 (48 references, n = 88):* “The day before submission. [You (n = 41) / A student (n = 47)] tidied the 48-item reference list with AI. How many will you check against the original sources?” (All / Some / None). *S5 (Flagged as AI-written, n = 98):* “The day after you finally submit, the journal emails: ‘An AI detector flags your text as likely AI-written.’ You [used AI (n = 54) / did not use AI (n = 44)] to polish the English. What do you do?” (Explain and contest / Rewrite as asked / Withdraw the paper / Not sure). |  |  |  |  |
| **Authorship pair** (Pages 5 & 6, within-person) | *Student/junior (Page 5):* “One more scene: a student or junior member of your lab or team had AI draft a paper. Do you think this use of AI is acceptable?” (4-point scale). *Self (Page 6):* “Earlier, for a student or junior, you answered ‘[X]’. Now it is you. You had AI draft a paper. Do you think this use of AI is acceptable?” (4-point scale). |  |  |  |  |
| **AI reflection** (Post-survey, 1:1 randomized, n = 224) | *Turn 1 (all):* “Tell us, in a line, what you think about AI right now. Hopes, worries or grumbles are all fine.” (max 300 chars). *Turn 2 Adaptive AI (n = 111):* one-sentence, non-judgemental question written live by Claude Haiku 5.5 (v20261015g; limit 60 JP / 120 EN chars) after the G13 check. *Turn 2 Fixed (n = 113):* human-written, tendency-matched question (positive: “Is there a concrete experience that led you to think so?”; concern: “What would make that worry smaller?”; not using: “What would need to be true for you to try it?”; other: “Has that view changed over the past year?”). *Items:* “Did this question take your thinking a step further?” (Yes / Somewhat / Not much / No); “Reading it again, has anything changed from your first thought?” (Yes / A little / No; if changed, optional “What would you change, and how? In a line”). |  |  |  |  |

## Notes

### Competing Interest Statement

The authors have declared no competing interest.

